# Repeated winning experiences of C57BL/6J mice lead to variable outcomes in competition with ICR mice

**DOI:** 10.64898/2026.12.12.773572

**Authors:** Kyoto Adachi, Kaichi Yoshizaki, Yoshiaki Shinohara

## Abstract

Successful and failure experiences shape subsequent behavior, with substantial individual differences in the direction and magnitude of these behavioral changes. Although the behavioral effects of such experiences have been studied extensively in rodents, the underlying mechanisms of individual differences in these effects remain poorly understood. Here we examined behavioral adaptation of C57BL/6J mice following repeated winning experience against a larger ICR mice using forced-win tube test, a modified method that a shutter was used to ensure wins behind the C57BL/6J mice. Repeated winning experience shifted from loser to winner in C57BL/6J mice with substantial individual differences. Intriguingly, this behavioral adaptation was also observed against the unfamiliar ICR mice that had not previously been used in the forced-win tube test. Finally, these behavioral adaptations were not associated with each other. These suggest that behavioral adaptation following repeated winning experience occurs not only in the social contexts experienced winning, but also in novel social contexts. Together, these findings demonstrate that our experimental paradigm provides a useful tool for investigating the factors underlying individual differences in experience-dependent behavioral adaptation.

## Introduction

Successful and failure experiences shape subsequent behavior, with substantial individual differences in the direction and magnitude of these behavioral changes [1,2]. This phenomenon, often described as the “Matthew effect” or “success breeds success,” has been discussed across a wide range of human activities, including education and sports [3,4]. According to psychological momentum theories, an initial success can alter individuals’ perceptions of their own ability and their expectations of future performance, thereby facilitating subsequent success [5]. However, the extent to which success experiences reliably promote subsequent success remains debated [6], raising the possibility that the effects of success experiences may vary across individuals.

Similar effects have also been observed in animals, where previous winning experiences can further enhance subsequent competitive performance. Repeated winning experiences have been shown to increase the probability of winning subsequent encounters, a phenomenon commonly referred to as the “winner effect” [7–10]. Experimental manipulation of winning experience has likewise shown that forced winning in the tube test can elevate subsequent social rank [11]. Importantly, the effects of winning experience can extend beyond the specific opponents with whom the experience was acquired, influencing subsequent competitive interactions with unfamiliar individuals [12]. These findings suggest that the effects of winning experience can promote further winning, and that the effects of this experience can generalize beyond the specific to unfamiliar encounters. However, whether such generalization varies across individuals remains unclear. Experimental studies have further shown that the expression of the winner effect can depend on the context in which winning occurs and on post-victory physiological responses, including testosterone signaling [13–16]. Given the individual variability reported in the effects of success experiences in humans, animal models that capture individual differences in responses to winning experience may provide a useful framework for understanding the mechanisms underlying such variability.

In the present study, we examined individual differences of the behavioral adaptation following repeated winning experience. Based on a previous study [17], we used larger, unfamiliar ICR mice as opponents for C57BL/6J mice and subjected them to repeated winning experience with the forced-win tube test. We found that repeated winning experience promoted a shift from losing toward winning, but the extent of this behavioral adaptation varied substantially among individuals. Importantly, this behavioral adaptation was also observed against the opponents had not previously been used in the forced-win tube test. These findings suggest that behavioral adaptation behavioral adaptation to repeated winning experience can generalize to novel social contexts, with substantial individual differences in the extent of this generalization.

## Materials and Methods

### Animal

All animal experiments were approved by the Institutional Review Board of the University of Yamanashi (the registration number is A7-22) and were carried out in accordance with the National Institutes of Health guidance for the care and use of laboratory animals. Seven-week-old male C57BL/6J and ICR mice were purchased from Japan SLC, Inc. (Hamamatsu, Japan). After a 1-week habituation period, each C57BL/6J mouse was randomly paired with one specific ICR mouse. All animals were maintained under a 12 h dark-light cycle (light from 08:00 to 20:00) at 23 ±1 ◦C with ad libitum access to food and water.

### Classical tube test

Classical tube test was performed as described previously [17–19]. Mice were placed into a head-to-head position at the opposite ends of a transparent Plexiglas tube (300 mm length with 34 mm inner diameter). Mice that retreated until their entire body had exited the tube were defined as ‘‘losers’’, whereas the other mice were defined as “winners”. Tube tests were performed between all possible C57BL/6J-ICR combinations before [PRE] and after forced-winning intervention [POST].

### Forced-winning tube test

Forced-winning tube test was performed using the same apparatus as the tube test according to previous paper [Deng et al, 2025]. Mice were placed into a head-to-head position at the opposite ends of the tube. A transparent shutter was inserted behind the C57BL/6J mouse to prevent retreat. The mice were then allowed to interact until the ICR mouse retreated the tube. Each C57BL/6J mouse had been randomly assigned to one specific ICR mouse in advance [Paired]. All remaining C57BL/6J–ICR combinations were designated as the *non-paired* group [Non-paired]. Only the Paired combinations were subjected to the forced-win tube test.

### Statistical analyses

Data are presented as the mean ± standard deviation (SD), histogram, heatmap, bubble plot or scatter plot. Statistical analyses were performed using Microsoft Excel (Microsoft Corp., Redmond, WA, USA), and IBM SPSS Statistics (version 29.0.2.0 (20); IBM Corp., Armonk, NY, USA). Student’s *t*-test, the chi-square test, the Wilcoxon signed-rank test, one-way analysis of variance (ANOVA), logistic regression analysis, mixed analysis of variance (mixed ANOVA), and Pearson’s correlation analysis were used as appropriate. A *P* value < 0.05 was considered statistically significant.

## Results

### C57BL/6J mice exhibit an initial competitive disadvantage against unfamiliar ICR opponent

To characterize an initial competitive behavior between unfamiliar opponents, C57BL/6J male mouse underwent two consecutive tube test trials (PRE) against a novel ICR male mouse (Fig.1a), a strain larger and heavier body weight (Fig.1b). Consistent with previous reports [17–19], almost all C57BL/6J male mice lost against unfamiliar ICR male mice (Fig.1c). Quantitative analysis revealed that only 4% of C57BL/6J male mice won both trials, whereas 82% lost both trials against unfamiliar ICR male mice. The distribution of win/loss outcomes was significantly different from that expected by chance (χ^2^ test, *p* < 0.001, Fig.1d). The body weight difference between C57BL/6J and ICR male mouse was comparable among the three outcome groups (two-win, one-win, two-lose) (Fig.1e), and not associated with win-ratio in logistic regression analysis (Fig.1f). These results suggest that C57BL/6J male mice are disadvantaged against unfamiliar ICR male mice, however, the body weight differences alone are not sufficient to explain the observed competitive outcomes.

**Figure 1.**
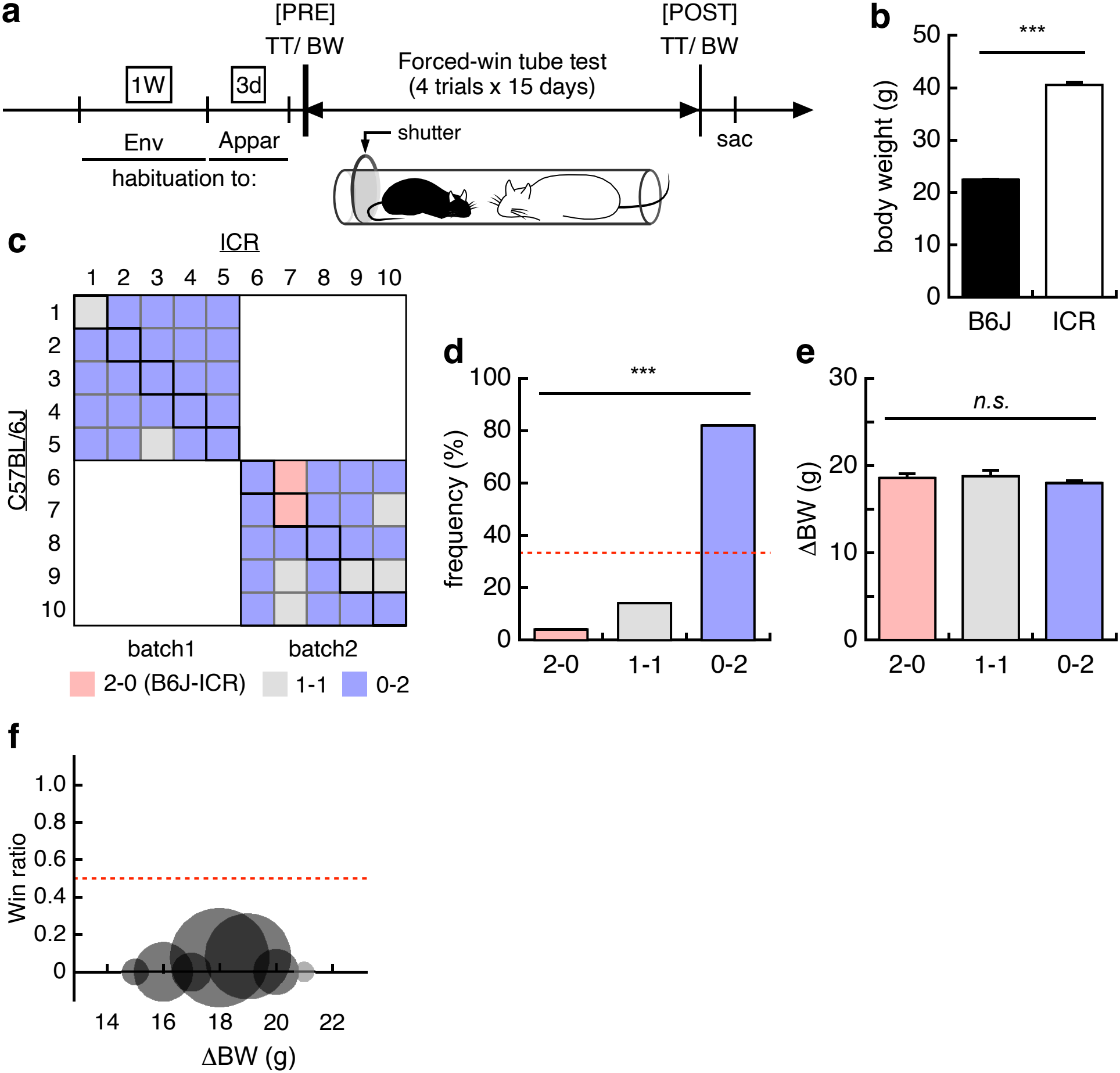
C57BL/6J mice are defeated by ICR mice in the tube test. (a) Experimental design. Male C57BL/6J mice were examined against unfamiliar male ICR mice in the [PRE] tube test. (b) Body weight of C57BL/6J and ICR mice. (c) Representative outcomes of the [PRE] tube test. (d) Frequency of C57BL/6J mice classified by tube test outcomes. (e) Body weight differences between ICR and C57BL/6J mice according to tube test outcomes. (f) Bubble plot showing the relationship between body weight differences and winning ratio in the [PRE] tube test. 2-0: 2 wins-0 losses (pink/ warm), 1-1: 1 win-1 loss (gray/ neutral), and 0-2: 0 wins and 2 losses (blue/ cool). B6J: C57BL/6J. Data are presented as mean ± SD, histogram, and bubble plot. *** *p*<0.001, *n.s.* not significant determined Student t-test, chi-squared test, one-way ANOVA, and logistic regression analyses.

### Repeated winning experience enables some C57BL/6J mice to overcome an initial competitive disadvantage

To examine whether repeated winning experience altered subsequent competitive outcomes, C57BL/6J male mice were subjected to forced-win tube tests (4 trials per day for 15 days; 60 trials in total), and then underwent two consecutive tube test trials (POST) against the ICR male mouse opponent used in the initial tube test (Fig.2a). Despite the persistent body weight difference (Fig.2b), some C57BL/6J male mice shifted to winning against the ICR opponents following the forced-win training (Fig.2c). Quantitative analysis revealed that 30% of C57BL/6J male mice won both trials, whereas 58% lost both trials against the ICR male mice, a distribution that remained significantly different from that expected by chance (χ^2^ test, *p* < 0.001, Fig.2d). Furthermore, the numbers of wins significantly increased following repeated winning experience (Wilcoxon signed-rank test, one-tailed, *p* < 0.001). The body weight difference was significantly greater in the two-lose group than in the two-win and one-win groups (Fig.2e), and was significantly associated with the win ratio in logistic regression analysis (Fig.2f). These results suggest that repeated forced-win experiences can alter subsequent competitive outcomes, with some C57BL/6J male mice overcoming their initial competitive disadvantage and shifting from losing to winning. However, differences in body weight may also contribute to these competitive outcomes.

**Figure 2.**
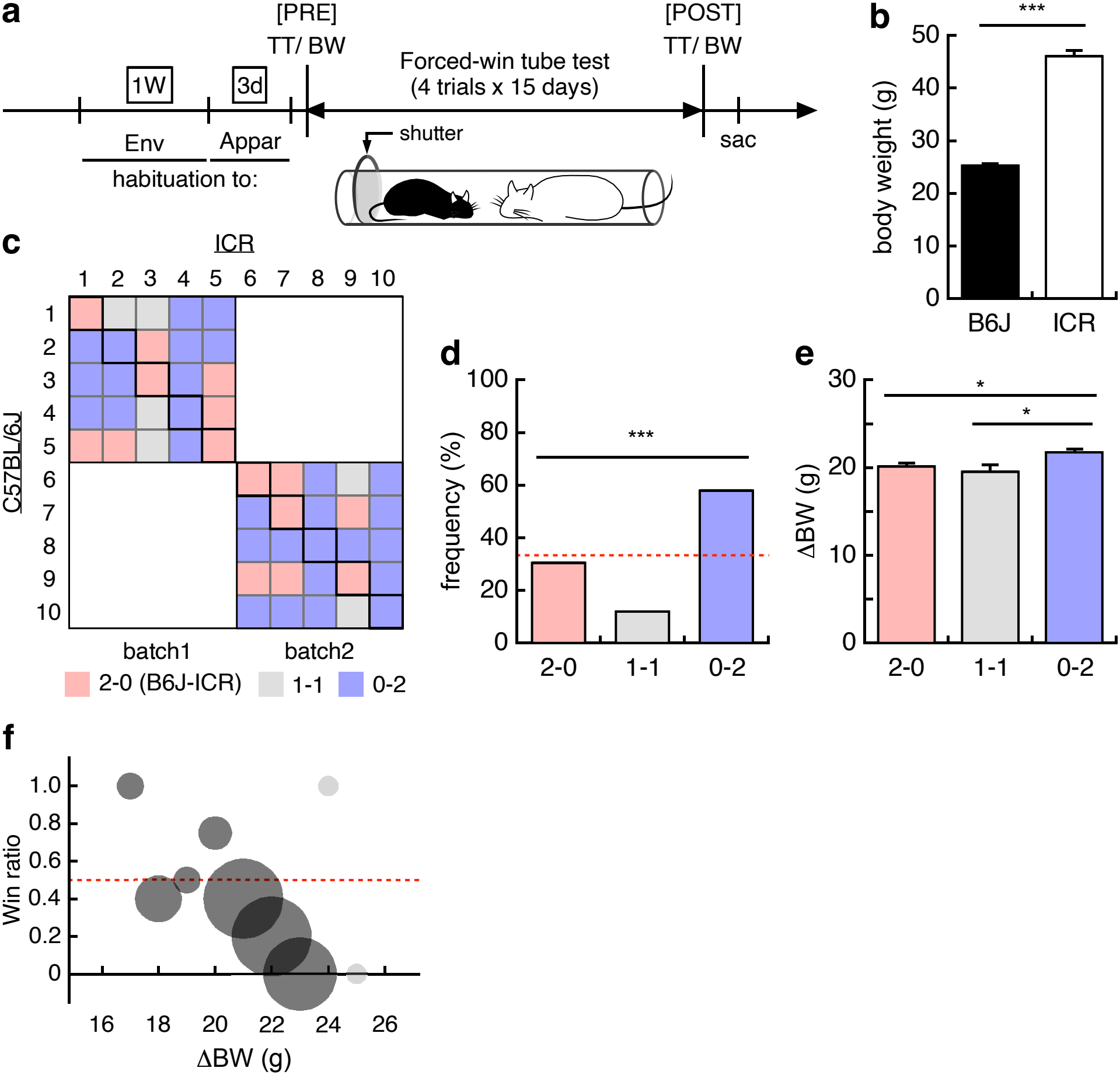
Forced-win experience induces acquisition of winning behavior in a subset of C57BL/6J mice. (a) Experimental design. Male C57BL/6J mice were reexamined against male ICR mice that had subjected to the forced-win tube test in the [POST] tube test. (b) Body weight of C57BL/6J and ICR mice. (c) Representative outcomes of the [POST] tube test. (d) Frequency of C57BL/6J mice classified by tube test outcomes. (e) Body weight differences between ICR and C57BL/6J mice according to tube test outcomes. (f) Bubble plot showing the relationship between body weight differences and winning ratio in the [POST] tube test. Bubble size represents the frequency of each outcome. 2-0: 2 wins-0 losses (pink/ warm), 1-1: 1 win-1 loss (gray/ neutral), and 0-2: 0 wins and 2 losses (blue/ cool). B6J: C57BL/6J. Data are presented as mean ± SD, histogram, and bubble plot. * *p*<0.05, *** *p*<0.001 determined Student t-test, chi-squared test, one-way ANOVA, and logistic regression analyses.

### Repeated winning experience generalizes to non-paired ICR opponents in some C57BL/6J mice

To examine whether the effects of the repeated winning experience on subsequent competitive outcomes were opponent-specific, competitive outcomes were reanalyzed separately according to whether the ICR opponents had been used during the repeated winning tube test (paired) or had not (non-paired). In the paired group, the proportion of C57BL/6J mice that won both trials increased from 10% to 60%, whereas the proportion that lost both trials decreased from 70% to 40%, resulting in a significant shift in distribution of competitive outcomes following repeated winning experience (Wilcoxon signed-rank test, one-tailed, *p* = 0.031, Fig.3a). This shift was not attributable to differences in body weight (Fig.3b). In the non-paired group, the proportion of C57BL/6J mice that won both trials also increased from 2.5% to 22.5%, whereas the proportion that lost both trials decreased from 85.0% to 62.5%, indicating a significant shift in the distribution of competitive outcomes following repeated winning experience (Wilcoxon signed-rank test, one-tailed, *p* = 0.002, Fig.3c). However, unlike in the paired group, body weight difference was significantly greater in mice that lost both trials than in those that won both trials or won one trials (Fig.3d). Logistic regression analysis further revealed a significant association between body weight difference and win ratio (Fig.3e). Consistent with the shift in competitive outcome distribution, the numbers of win in each mouse also significantly increased following repeated winning experience in both paired (Fig.3f) and non-paired group (Fig.3g). To further determine whether the competitive outcomes against paired opponents impact competitive outcomes against non-paired opponents, the numbers of win against non-paired opponents was compared according to competitive shift against paired opponents.

**Figure 3.**
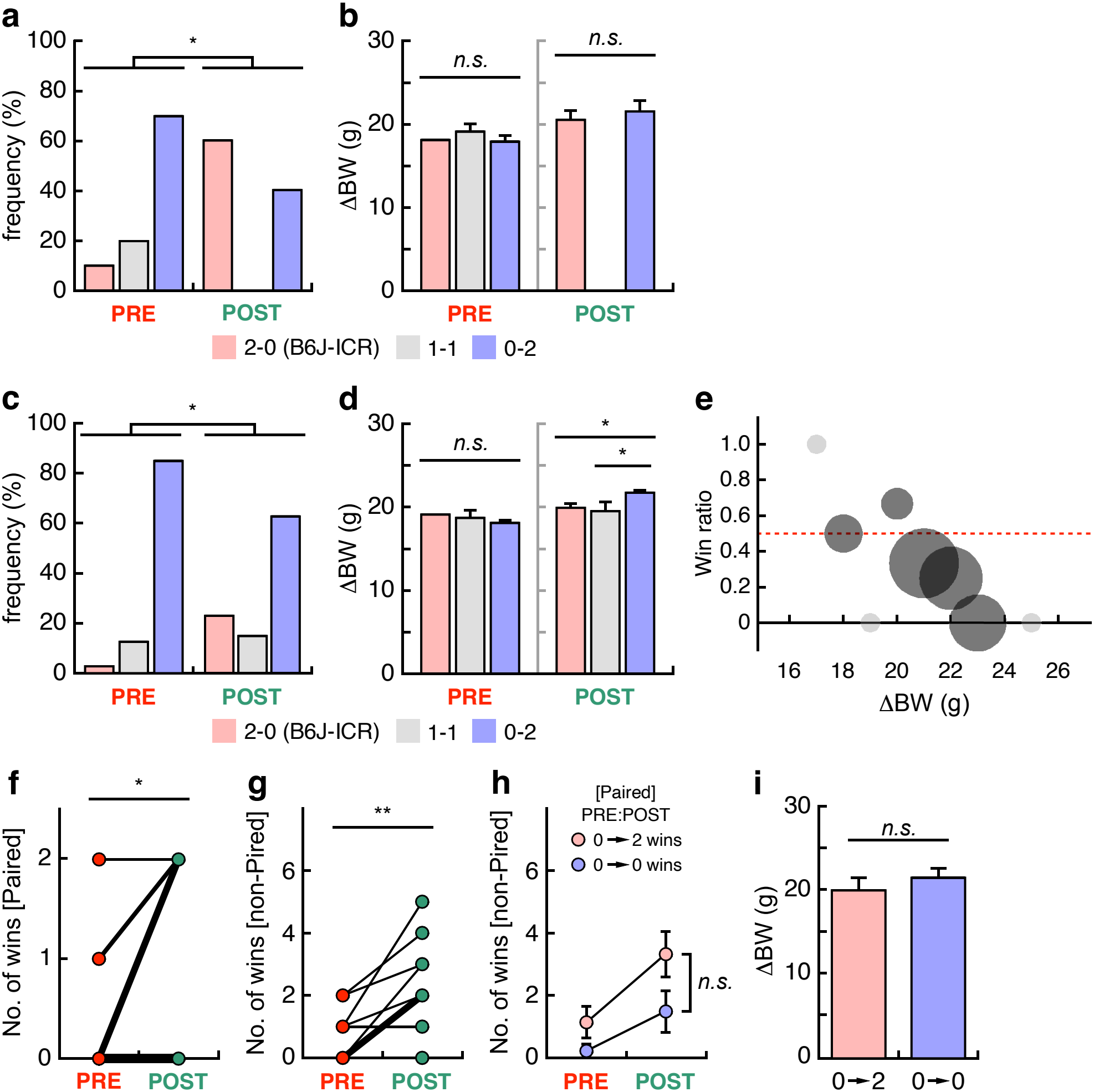
Forced-win experience extended winning to non-paired ICR opponents (a) Frequency of C57BL/6J mice classified by tube test outcomes against paired opponents. (b) Body weight differences between ICR and C57BL/6J mice against paired opponents. (c) Frequency of C57BL/6J mice classified by tube test outcomes against non-paired opponents. (d) Body weight differences between ICR and C57BL/6J mice against non-paired opponents. (e) Bubble plot showing the relationship between body weight differences and winning ratio against non-paired opponents. Bubble size represents the frequency of each outcome. (f) Individual changes in tube test outcomes from PRE to POST against paired opponents. (g) Individual changes in tube test outcomes from PRE to POST against non-paired opponents. (h) Numbers of winning for C57BL/6J mice against paired or non-paired ICR, restricted to C57BL/6J mice that lost both PRE tube tests. (i) Body weight differences between ICR and C57BL/6J mice, restricted to C57BL/6J mice that lost both PRE tube tests. 2-0: 2 wins-0 losses (pink/ warm), 1-1: 1 win-1 loss (gray/ neutral), and 0-2: 0 wins and 2 losses (blue/ cool). Data are presented as histogram, mean ± SEM, bubble plots and line graphs. * *p*<0.05, ** *p*<0.01, *** *p*<0.001, *n.s.* not significant determined Wilcoxon signed-rank test, one-way ANOVA, logistic regression analyses and paired t-test, and mixed ANOVA.

Numbers of win against non-paired opponents significantly increased between PRE and POST following repeated winning experience (*F*_(1,5)_=9.01, *p*=0.030), whereas the numbers of wins were not significantly different between the 0→0 wins and 0→2 wins subgroups (*F*_(1,5)_=1.79, *p*=0.239, Fig.3h). Also, no significant difference in body weight difference was observed between competitive shift against paired opponents (Fig.3i). These results suggest that the effects of repeated winning experience were generalized to other social competitors, which was independent of the competitive outcomes against the paired opponents.

### Putative social rank is associated with competitive outcomes with non-paired opponents

Finally, we assessed whether social rank among C57BL/6J mice was associated with the competitive outcomes in the paired and non-paired groups. Putative social rank was defined within each batch primarily based on body weight increase over the course of the forced-win experience, with competitive outcomes during the initial encounters (Fig.4a) [20,21]. In the paired group, putative social rank was not significantly correlated with the number of wins following the repeated winning experience (Fig.4b). By contrast, the non-paired group exhibited a significant positive correlation, with the number of wins increasing with putative social rank (Fig.4c). These results suggest that social rank established during the forced-win experience may contribute to subsequent competitive outcomes against non-paired, but not against paired opponents.

**Figure 4.**
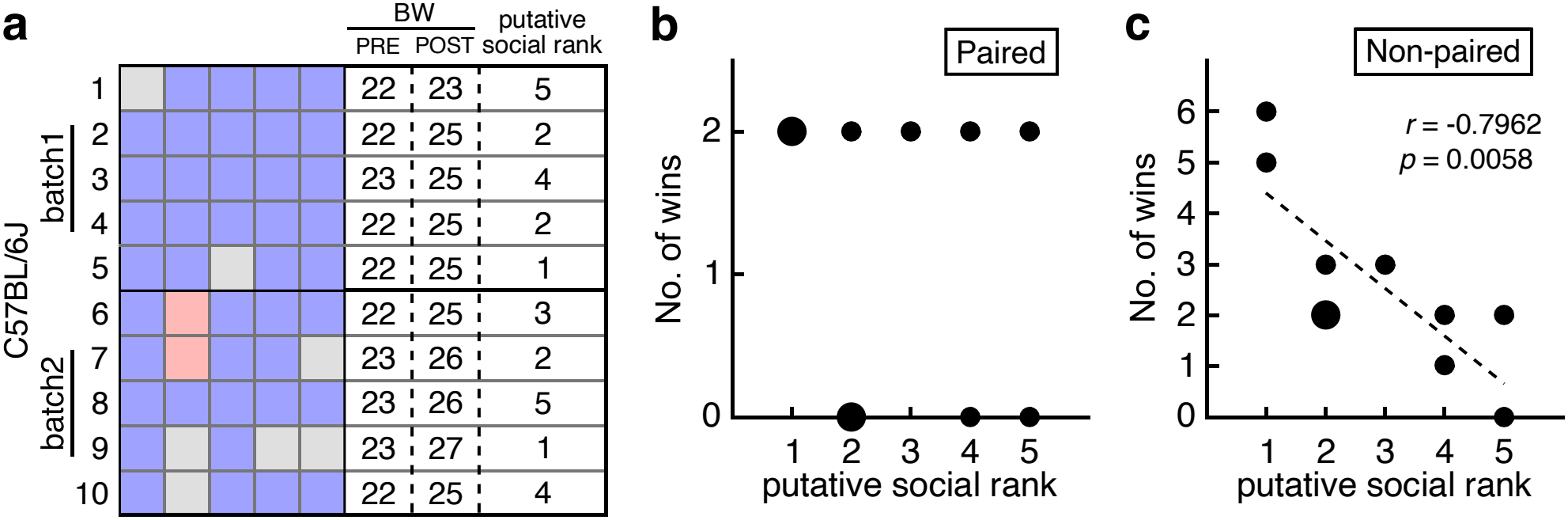
Putative social rank within C57BL/6J mice is associated with wins against non-paired ICR opponents, but not paired ICR opponent (a) Putative social ranking of C57BL/6J mice based on tube test outcomes [PRE] and body weight differences between ICR and C57BL/6J mice. (b) Pearson correlation analysis between putative social ranking and numbers of wins against paired opponents. (c) Pearson correlation analysis between putative social ranking and numbers of wins against non-paired opponents.

## Discussion

In the present study, we found that C57BL/6J male mice exhibited an initial competitive disadvantage against unfamiliar ICR male mice. Repeated-winning experience altered subsequent competitive outcomes in some C57BL/6J male mice; shifting loser to winner. Notably, this behavioral alteration was observed not only with paired ICR opponents but also generalized to non-paired ICR opponents. Furthermore, the social rank among C57BL/6J male mice formed during the winning experience was associated with competitive outcomes against non-paired, but not against paired opponents.

First, C57BL/6J male mice exhibited a marked competitive disadvantage against unfamiliar ICR male mice, with 82% of the mice losing both of the two consecutive tube-test trials (Fig.1c, d). A similar result was previously reported that 8 of 11 C57BL/6J mice lost against larger CD1 mice [17]. One possible explanation is the difference of body weight, since body weight and weight loss have been shown to correlate with social rank in several rodent studies [Blanchard *et al*, 1995; Robbers *et al*, 2021]. However, evidence from studies using C57BL/6J mice is controversial, with conflicting findings regarding the relationship between body weight and social rank[22,23]. Our findings revealed no significant difference in body weight among the tube test outcomes (Fig.1e, f), suggesting that the marked competitive disadvantage of C57BL/6J mice against unfamiliar ICR opponents is not attributed to solely to body weight differences.

Repeated winning experience promoted a shift from loser to winner against unfamiliar ICR opponents in our study (Fig.2c, d), consistent with previous finding that winning experience enhances subsequent aggressive and competitive behavior, referred to as the “winner effect” [11,12]. At the neural circuit level, previous work has demonstrated that a history of winning can induce plasticity in the mediodorsal thalamus-dorsomedial prefrontal cortex circuit, contributing to the maintenance and transfer of social dominance across competitive encounters [24]. These findings provide a potential neural framework for understanding how repeated winning experience may influence subsequent competitive behavior, although the neural mechanisms underlying the heterogeneous behavioral responses observed in the present study remain to be determined. However, the proportion of mice that shift from loser to winner was markedly lower in our study than in the previous studies in which almost all C57BL/6J mice that had established subordinate status through group housing shifted to dominant status following forced-win experience [11]. Several possible explanations for these discrepancies can be considered. One was physical characteristics of the opponents differed between studies. Whereas previous study used conspecific C57BL/6J mice with relatively small difference in body weight [11], we used larger ICR opponents. The greater physical asymmetry may have limited the extent to which repeated winning experience could overcome an initial tendency to lose. Consistent with this possibility, the two-lose group showed a significant greater body weight difference than the two-win group (Fig.2e, f). Another difference was how social rank was established between studies. In the previous study, social rank reflected prior social experience during group housing [11], whereas we assessed social rank in an initial encounter between unfamiliar opponents. Social hierarchy is influenced by multiple factors, including intrinsic attributes such as body size and prior social interaction history [10,13,25]. Our findings suggest that the underlying mechanisms may differ between social rank established through initial encounters and prior social experiences, as the same repeated winning experience procedure elicited different behavioral responses.

The effects of repeated winning experience generalized beyond the opponents used for the forced-win tube test, extending to non-paired ICR opponents (Fig.3c). A similar finding was reported that repeated winning experience promoted the generalization of aggressive behavior toward unfamiliar opponent in the resident-intruder test [10,12,13]. Thus, behavioral effects of repeated winning experience can extend the opponents involved in the winning experience. However, the behavioral concepts might be different in nature between the two studies; the previous study demonstrated the generalization of enhanced aggression within the same environment, whereas our findings show that the effects of winning experience acquired in one environment (forced-winning tube test) generalize to other environment (classical tube test). These findings raise the possibility that experience-dependent behavioral generalization may be either context-dependent [12] or context-independent.

Finally, we found that putative social rank, estimated based on body weight gain during repeated winning experience and competitive outcomes during initial encounters [20,21,26–28], was associated with competitive outcomes against non-paired opponents, but not paired opponents. These findings suggest that social rank may be related to the generalization of behavioral adaptation following repeated winning experience. However, the direction of this relationship remains unclear. One plausible explanation is that repeated winning experience may alter social rank within the C57BL/6J group, potentially influencing subsequent competitive outcomes against non-paired opponents. Nevertheless, the generalization of behavioral adaptation is unlikely to be explained solely by social rank within a small group, suggesting that other experience-dependent factors may also contribute to the generalization of competitive outcomes. Further studies are necessary to uncover to determine underlying mechanisms of repeated winning experience on competitive behavior and its generalization.

## Author contributions

KA and KY performed the experiments. KY and YS conceived and designed the study, analyzed the data, prepared the figures, and wrote the manuscript.

‘Declarations of interests: none’

## Acknowledgements

The authors sincerely thank lab members for their valuable support in the experiments, and Mrs. Kazuko Sawanobori for animal care. We are also grateful to Mr. Tooru Hirai, faculty of engineering center for creative technology for designing and fabricating forced-win tube test apparatus. This research was supported by JSPS KAKENHI Grants #26K00593 (to K.Y.) and a Research Community Formation Acceleration Project from the University of Yamanashi (to K.Y.).

